# The conserved transmembrane protein HigX rewires aerobic respiration pathways in *Caulobacter crescentus*

**DOI:** 10.64898/2026.12.12.773539

**Authors:** Nikolaj V. Hansen, Isabella Thorud, Sebastian Nielsen, Arkadiusz Nawrocki, Martin R. Larsen, Clare L. Kirkpatrick

## Abstract

Transcription factors in bacteria are usually cytoplasmic proteins. However, a subset of them are associated with the inner membrane, through transmembrane helices or other membrane association domains. The significance of this spatial restriction is unclear, but may serve to transmit biophysical information regarding membrane status to gene regulation networks. Here we use quantitative proteomics to investigate the function of a conserved transmembrane regulator, HigX, and show that it is involved in control of cell envelope maintenance and energy metabolism. Deletion or overexpression of HigX modulated the expression of hundreds of proteins, while cross-referencing the proteomics data with HigX genome-wide binding profiles obtained from ChIP-Seq showed that many of these proteins were transcribed from genes with HigX-bound promoters. Among these we observed differential abundance of many outer membrane proteins and electron transport chain components. Our data support a model where HigX regulates production of respiratory and other membrane proteins in an oxygen-independent manner, allowing the cell to modulate membrane protein content and energy metabolism in response to membrane status and/or cell shape. These findings clarify the role of this family of transcription regulators and suggest a novel mechanism for how surveillance of cell membrane status may be integrated into central metabolism.

## Introduction

Adaptation to a constantly changing environment, wherein fluctuations in temperature, osmotic pressure, nutrient availability, pH, and oxygen concentration are frequent, is essential for bacterial survival. To persist under such conditions, bacteria have evolved intricate signaling and regulatory networks that allow them to sense environmental cues and respond accordingly. These adaptive responses are frequently mediated by two-component systems (TCS), which consist of a sensor histidine kinase that detects specific environmental stimuli and a response regulator that modulates gene expression to produce the appropriate physiological response. Upon reception of the activating signal, the sensor kinase phosphorylates the response regulator, converting it into an active form capable of gene regulation ^1^. Sensor kinases often contain one or more sensory domains responsible for signal reception and transduction towards the histidine kinase catalytic domain, allowing for potentially multiple signals to feed into an individual TCS ^2, 3^.

The aquatic bacterium *Caulobacter crescentus* possesses many TCS in its genome ^4^, which it employs both for environmental sensing ^5–7^ and for regulation of its cell cycle ^8^. One of the key environmental factors that it must adapt to is the oxygen level in its surroundings. As an obligate aerobe, it cannot use any terminal electron acceptor other than oxygen for respiration and energy generation. Yet, aquatic environments colonized by bacteria can quickly become microaerobic or anaerobic away from the air-water interface ^9^. In order to proliferate in microaerobic zones, *Caulobacter crescentus* encodes both high- and low-oxygen affinity terminal oxidase complexes, allowing it to activate production of high-affinity oxidases when oxygen levels decrease ^10^. They are activated at the level of transcription, via the conserved regulatory network known as the Fix system (Figure 1A). At its uppermost level, this system consists of a TCS called FixLJ, where FixL is a sensor kinase with a heme-containing PAS sensory domain and FixJ is its cognate response regulator. In oxygenated conditions, molecular oxygen binds to the PAS domain and inhibits FixL kinase activity. When the oxygen concentration is low, it dissociates from the iron-heme complex in the PAS domain which permits FixL to autophosphorylate and then phosphorylate FixJ. Phosphorylated FixJ activates the promoters of other transcriptional regulators encoded by *fixK*, *ftrA* and *ftrB*. The FixK transcription factor reciprocally regulates all four of the operons encoding terminal oxidase complexes, repressing transcription of the low oxygen-affinity oxidases and activating the high oxygen-affinity oxidases, while FtrA and FtrB regulate carbon and nitrogen metabolism ^10^. Thus, activating the Fix system leads to a higher proportion of the high-affinity terminal oxidases in the electron transport chain, maintaining the ATP synthesis capacity of the cell despite the decrease in concentration of oxygen. FixK positively regulates the promoter of FixLJ, creating a transcriptional positive feedback loop in the system. To provide an exit from this feedback loop and allow the cells to express the low-affinity oxidases again, FixK additionally upregulates production of a response regulator-like protein, FixT, which inhibits the signalling pathway by competing with FixJ for phosphate transfer from FixL ^11^, thereby preventing FixJ from continuing to activate the downstream part of the network via FixK.

**Figure 1.**
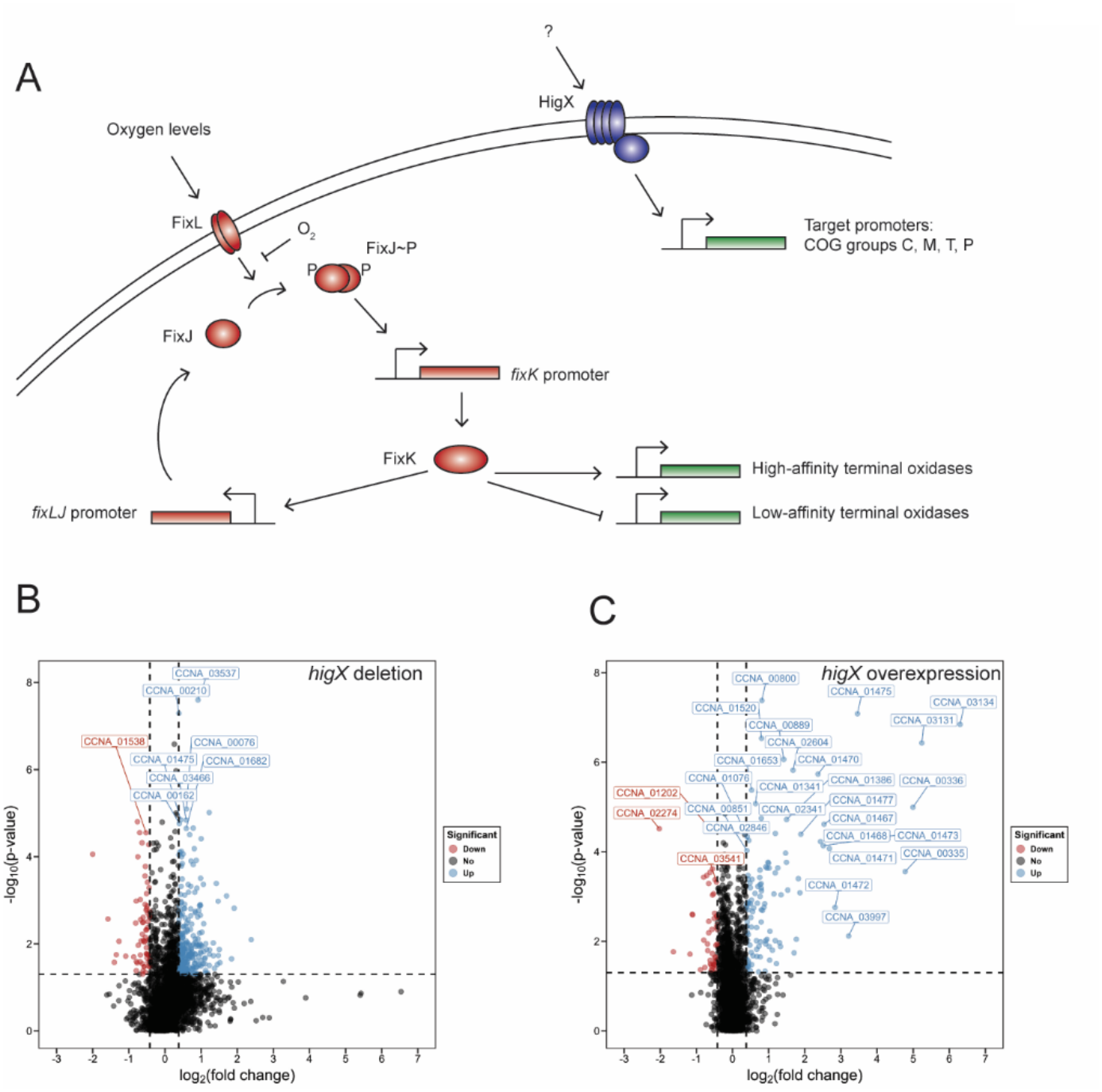
HigX deletion and overexpression both have substantial effects on the Caulobacter proteome. (A) Scheme of gene regulation by the Fix system two-component system FixLJ and transcription factor FixK (left) and the transmembrane transcription factor HigX (right). (B, C) Distribution of differentially expressed proteins in *higX* deletion (B) and *higX* overexpression (C) conditions, visualized by volcano plot. Threshold dashed lines indicate log_2_(fold change) values corresponding to 30% up- or downregulation (vertical lines) and p < 0.05 (horizontal line).

In addition to TCS, bacteria employ one-component systems, multi-domain (and occasionally membrane-bound) transcription factors which directly transduce internal, external or cell envelope-localised signals to gene expression within the same protein, to adapt to changing environments. These systems are less well-studied than TCS, but in general will detect a specific type of signal and activate a limited regulon of genes in response, as exemplified by the *Vibrio cholerae* transmembrane transcription factor ToxR which activates genes for outer membrane porins and the cholera toxin upon sensing bile salts ^12, 13^. Although localizing transcription factors to the membrane would seem counter-intuitive, given the spatial restriction that it imposes on the DNA-binding domain, recent genomic analysis has discovered that transmembrane transcription regulators (TTRs) are more prevalent than previously assumed in both bacteria and archaea. Many of them have structural properties that are consistent with lipid raft association and/or signal transduction based on the state of the cytoplasmic membrane ^14^. The most prevalent arrangement of a TTR is a single-pass transmembrane helix with a helix-turn-helix DNA binding domain ^14^. However, *Caulobacter crescentus* contains a small group of unusual TTRs which all possess multiple transmembrane helix bundles (3, 4 or 8 helices) together with a LytTR DNA binding domain ^15^. This domain is less widespread than the classic helix-turn-helix DNA-binding fold, but is found in a wide range of bacteria (outside of the *Caulobacter* genus it appears to be found mainly in cytoplasmic proteins) where they can be involved in various cellular processes such as virulence, biofilm production, toxin production and motility, depending on species ^15^.

One of the Caulobacter LytTR-family TTRs, *higX* (CCNA_03131), is located downstream of a *higBA* toxin-antitoxin system, which is under the control of the SOS response due to a LexA binding site in its promoter, in addition to the classical transcriptional repression by the DNA-binding antitoxin HigA ^16^. Although this placement is reminiscent of toxin-antitoxin systems which contain additional components that contribute to the stability or regulation of the toxin-antitoxin system ^17–20^, HigX had only minimal regulatory influence on the HigBA toxin-antitoxin system. Instead, this genomic arrangement resulted from a probable insertion of *higBA* and its LexA-dependent promoter into the upstream region of *higX*, in a small number of *Caulobacter crescentus* strains (including the widely used lab strains NA1000 and CB15), while *higX* without *higBA* was highly conserved across the alpha-proteobacteria ^21^. In NA1000, this places the *higX* TTR under the control of LexA and the SOS response along with *higBA*. Analysis of genome-wide binding of HigX by ChIP-Seq in NA1000 showed that it binds many loci associated with cell envelope biogenesis and energy production (based on COG analysis), suggesting that in this strain HigX connects cell envelope regulation to the SOS response ^21^. However, this does not account for the high level of conservation of *higX* orthologues in other bacteria where it is SOS-independent.

In order to further study the role of HigX, we investigated proteome-wide changes in the NA1000 strain as a consequence of *higX* deletion or overexpression. Cross-referencing the quantified proteome changes with the existing HigX ChIP-Seq dataset uncovered a striking convergence of differentially abundant proteins with HigX binding sites, associated with the Fix system proteins (especially FixK and the FixK-dependent terminal oxidases). This multi-omics approach allowed us to identify HigX as a novel regulator of energy metabolism. As this study was performed in wild type (WT) genetic background with no perturbation of the SOS response, it suggests that this regulatory mechanism could be generally conserved across the alpha-proteobacteria and may provide the first indication of how a TTR directly links cell membrane status with central metabolism.

## Experimental procedures

### General growth conditions

All *Caulobacter crescentus* strains were grown at 30°C in peptone-yeast extract (PYE) medium. Gentamicin was used at 1 μg/ml for *Caulobacter* cultures containing pMT335, pMT335-*fixK* or pMT335-*higX* plasmids. Tetracycline was used at 1 μg/ml for *Caulobacter* cultures containing plac290 promoter-reporter plasmids. Vanillate solution for induction was used at 50 μM, with the stock solution prepared at 50 mM and adjusted to pH 8.0 with NaOH.

### Label-free quantitative mass spectrometry

Starter cultures were inoculated from single colonies and grown overnight to stationary phase. These were used to inoculate new 5 ml cultures, with vanillate added to the strains containing pMT335 control plasmid or pMT335-*higX* to induce overexpression. These were grown to mid-exponential phase, normalized to an OD_600_ of 0.5 and 1 ml of each normalized culture was harvested by centrifugation, after which supernatants were removed and cell pellets were immediately frozen in dry ice. Five biological replicates were prepared for WT and Δ*higX* cultures, and three biological replicates were prepared for WT containing either pMT335 or pMT335-*higX*.

Proteins from culture pellets were extracted in 100 µL 3% sodium deoxycholate (SDC) in 100 mM HEPES, pH 8.5, by probe sonication using a Q125 Sonicator (Qsonia) (2×20 sec at 40% amplitude). After sonication, the samples were heated to 95 °C for 5 min and subsequently centrifuged for 20 min at 21000g. After centrifugation, the supernatant was transferred to another low bind Eppendorf tube, and the protein concentration was measured using an Implen NanoPhotometer N60 at 280 nm. A total of 30 µg of protein was taken for each sample and subjected to reduction using 10 mM DTT for 30 min at room temperature, followed by reduction with 20 mM iodoacetamide for 30 min at room temperature in the dark. The alkylation reaction was terminated by adding 5 mM DTT for 15 min at room temperature. Homemade modified Trypsin ^22^ was added (3%) and the samples were incubated over night at 37 °C. After incubation, 1µg Trypsin was added and left incubating at 37 °C for 1 hour to secure efficient digestion. A total of 2% Formic acid was added following centrifugation at 21000g for 20 min to pellet the SDC. The supernatant was loaded onto microtiter plates for Data Independent Acquisition (DIA) LC-MS/MS.

For DIA LC-MS/MS a small aliquot of the tryptic peptides (corresponding to approximately 200 ng) was loaded directly onto a homemade analytical reversed phase (RP) column (20 cm analytical column, 100 µm ID packed with Reprosil-Pur C18-AQ RP material 1.9 µm (Dr. Maisch GmbH, Germany)) using a nanoEASY-LC instrument (Thermo Fisher Scientific) coupled to an Orbitrap Astral MS instrument (Thermo Fisher Scientific). The peptides were eluted directly into the MS instrument using a gradient of B-buffer (95% Acetonitrile in 0.1% formic acid) from 2-28% in 20 min, 28-40% in 5 min, 40-70% in 1 min, 70% for 3 min, 70-95% for 1 min and 95% for 3 min. The Orbitrap Astral was operated in DIA mode and each MS1 scan was performed from 400-1000 m/z at 240K resolution per 0.6 seconds using an AGC target value of 500%. The DIA was performed over the mass range of 400-1000 m/z using a 2Da window (Auto) and a normalized collision energy of 28% and a scan range in MS2 of 140-2000 m/z. Normalized AGC target value was set to 500% and the maximum injection time was 3.5 ms. Cycle time was fixed to 0.6 seconds.

### Bioinformatics and statistical analysis

DIA raw data files from the Orbitrap Astral (ThermoSCIENTIFIC) were imported to Spectronaut software (Biognosys, v19.9) and searched against *Caulobacter crescentus* (NA1000) fasta file in a directDIA (Deep) mode. Following settings were applied: enzyme - trypsin/P (specific), maximum 2 missed cleavages, 7-52 AA peptide length. Carbamidimethylation (C) set as fixed, Oxidation (M) set as variable modification, maximum of 3 variable modifications were allowed. Precursor Q value cut off was 0.01. Protein abundance was cross run normalized, proteins were quantified based on area (MS2); protein Q value was set to 0.01. Protein group false discovery rate set to 0.01. All raw files were searched together, and ratio calculation and results extraction were done for relevant pair of experimental conditions from the entire data set.

### Differential abundance analysis of quantitative proteomics

Abundance ratios and associated p-values were obtained from upstream processing. Proteins identified with < 2 unique peptides or containing missing p-values were discarded from downstream processing. Proteins were filtered using a p-value threshold of 0.05 and classified as enriched or depleted based on their abundance ratios, with proteins designated as enriched when FC > 1.30 and depleted when FC < 0.75. Volcano plots depicting log₂ fold change versus –log₁₀(p-value) were generated to visualize the distribution of differentially abundant proteins.

### COG enrichment analysis of quantitative proteomics and ChIP-Seq

COG functional annotations were obtained by using the EggNOG database ^23^ with the *Caulobacter* reference genome (NC_011916.1). Differentially abundant proteins, defined by the p-value and FC thresholds described above, were mapped to their corresponding COG categories based on locus tags. The distribution of COG categories within the enriched and depleted protein sets was then summarized to assess shifts in functional representation. Proteins lacking a COG classification were excluded from the visualizations. Existing ChIP-Seq data ^21^ were mapped to their COG category based on the closest locus tag to the ChIP peak in the same manner.

### GO term enrichment analysis of quantitative proteomics

GO term annotations for *Caulobacter crescentus* (NA1000) were obtained as a GOA file from the FTP site of the European Bioinformatics Institute (EBI) (ftp.ebi.ac.uk/pub/databases/GO/goa/proteomes, file dated 11/10/2026). This file contained 2608 GO-annotated proteins, corresponding to 67% annotation coverage of the total proteome. Differentially abundant proteins and total proteins detected were mapped to GO terms based on locus tags. Enrichment analysis was performed using the topGO package in R ^24^ and statistical significance of enrichment was evaluated using Fishers exact test based on locus tag counts, where p < 0.05 was considered significant. To ensure that pathways rather than individual proteins were detected, any occurrences of significantly enriched GO terms with only one annotated protein were excluded from the plots. 24 of these were found in the *higX* overexpression proteomics (9 Biological Process terms, 1 Cellular Component term and 14 Molecular Function terms) and none were found in the *higX* deletion proteomics.

### Beta-galactosidase reporter construction and assays

Promoters were amplified with Phusion DNA polymerase using primers described in Supplementary Table S1. PCR products and the plac290 transcriptional reporter plasmid were digested with EcoRI and XbaI and ligated together using NEB Electroligase, selected in E. coli TOP10 for tetracycline resistance and sequenced. Details of plasmids are in Supplementary Table S2, and strains are in Supplementary Table S3. Beta-galactosidase assays were carried out on early exponential phase cultures, containing vanillate for strains containing pMT335 derivatives. The assays were carried out as described by Miller ^25^ and data are aggregated from three or four independent biological replicates.

## Results

### HigX overexpression and deletion alter 5-10% of the detectable cellular proteome

To investigate the downstream effects of HigX *in vivo*, we decided to take a multi-omics approach by employing quantitative proteomics of *higX* deletion and overexpression strains and comparing the outcome to our previously determined HigX ChIP-Seq regulon. For the proteomics, we used label-free quantitative mass spectrometry (MS) with protein extracts from the following strains: WT and *ΔhigX* to investigate *higX* deletion, and WT with empty pMT335 or pMT335-*higX* to investigate *higX* overexpression. Variation between replicates was evaluated by principal component analysis, revealing that the proteomes of the WT and Δ*higX* strains did not show much overall variation from each other, although in both cases one of the five replicates was quite divergent from the other four (Figure S1A). Meanwhile, *higX* overexpression induced a large amount of variance (47.3%) on the PC1 axis relative to the empty vector control (Figure S1B). Proteome coverage was consistently high across the samples, with a range of 3046-3196 proteins identified (with ≥2 unique peptides) in the different comparisons, corresponding to 78–82% of the predicted *Caulobacter* proteome (3886 protein-coding genes). Significantly differentially abundant proteins in each comparison are listed in full in Supplementary Datasets 1 (*higX* overexpression) and 2 (*higX* deletion).

Differential abundance analysis identified significantly enriched and depleted proteins using p-values (p < 0.05) in combination with fold-change thresholds (enriched: FC > 1.30, depleted: FC < 0.75) (Table 1). *ΔhigX* had 321 differentially abundant proteins compared to WT, with 255 enriched and 66 depleted (Figure 1B), while *higX* overexpression from pMT335 led to 158 differentially abundant proteins relative to the empty vector control (110 enriched and 48 depleted) (Figure 1C). Thus, the number of differentially abundant proteins upon manipulation of HigX levels is lower than the number of peaks observed in the ChIP-Seq for HigX in WT (596 significantly enriched peaks), but still within the same order of magnitude, and correspond to 10% of the total detected proteins in the *higX* deletion comparison and 5.2% of the total detected proteins in the *higX* overexpression comparison. As expected, we detected the HigX protein overexpressed from the inducible promoter as one of the most highly differentially abundant proteins in the overexpression strain (labelled by locus tag CCNA_03131 in Figure 1C) and could quantify its fold change as approximately 38-fold increased over the native level observed in the empty vector control strain (in which the native *higX* gene is still present on the chromosome). However, the most highly differentially abundant protein during HigX overexpression was not HigX itself, but the product of the nearby gene CCNA_03134, annotated (based on homology) as an alpha/beta hydrolase, which was 79-fold increased over empty vector control. The function of this protein is not yet known, but it is highly conserved in genomic context adjacent to *higX* across a large number of *Caulobacter* and *Brevundimonas* species ^21^. The combination of the extensive genomic conservation of these two genes with each other, and the upregulation of CCNA_03134 in response to *higX* overproduction, suggests that these two proteins are likely to have a functional interaction.

**Table 1.** Overview of proteomic coverage and differential abundance in the MS datasets.

| Strain comparison | Proteins identified (≥2 unique peptides) | Percent coverage | Differentially abundant proteins | Enriched | Depleted |
|---|---|---|---|---|---|
| *ΔhigX* vs WT | 3196 | 82.2 | 321 | 255 | 66 |
| pMT335-*higX* vs pMT335 | 3046 | 78.4 | 158 | 110 | 48 |

### HigX affects proteins associated with the cell envelope, transport, and energy metabolism

As a first look into the biological role of HigX, we examined how the differentially abundant proteins from both comparisons were distributed among COG functional categories to understand which biological processes were most impacted. For the significantly enriched proteins in the *higX* deletion mutant, the most over-represented COG categories (excluding Function unknown [S]) were Energy production and conversion [C], Translation, ribosomal structure and biogenesis [J], Transcription [K] and Cell wall/membrane/envelope biogenesis [M] (Figure 2A). When *higX* was overexpressed, the significantly enriched proteins also showed clustering in COG categories Energy production and conversion [C], Translation, ribosomal structure and biogenesis [J], and Cell wall/membrane/envelope biogenesis [M] (Figure 2B). For both comparisons, the largest degree of COG category clustering was observed for category “Energy production and conversion” [C], which held the highest numbers of significantly enriched and significantly depleted proteins in both cases. In this group, several proteins involved in electron transport and oxidative phosphorylation were observed, in particular NADH or NADPH oxidoreductases, cytochromes, superoxide dismutase and subunits of the ATP synthase complex (Figure 2C). These were mainly observed in the *higX* deletion mutant relative to wild type and the majority of them were increased in abundance in the mutant (20 COG C proteins increased, 7 decreased abundance). Therefore, loss of function of HigX is associated with increased production of proteins associated with energy generation via aerobic respiration. The differentially abundant proteins in the next most enriched groups, COG classifications M (Cell wall/membrane/envelope biogenesis) and J (Translation, ribosomal structure and biogenesis) followed the same pattern of more differentially abundant proteins in *higX* deletion relative to overexpression, and most of the proteins were increased in abundance (Figure S2). However, some differentially abundant proteins were changed in both overexpression and deletion comparisons, and in the same direction (for example CCNA_03820 in COG M, or ribosomal proteins S20P, L22P, L27P, and L33P in COG J), suggesting that these changes are likely to be due to a general response to disruption of proper HigX abundance and function, not direct regulation of these genes by HigX.

**Figure 2.**
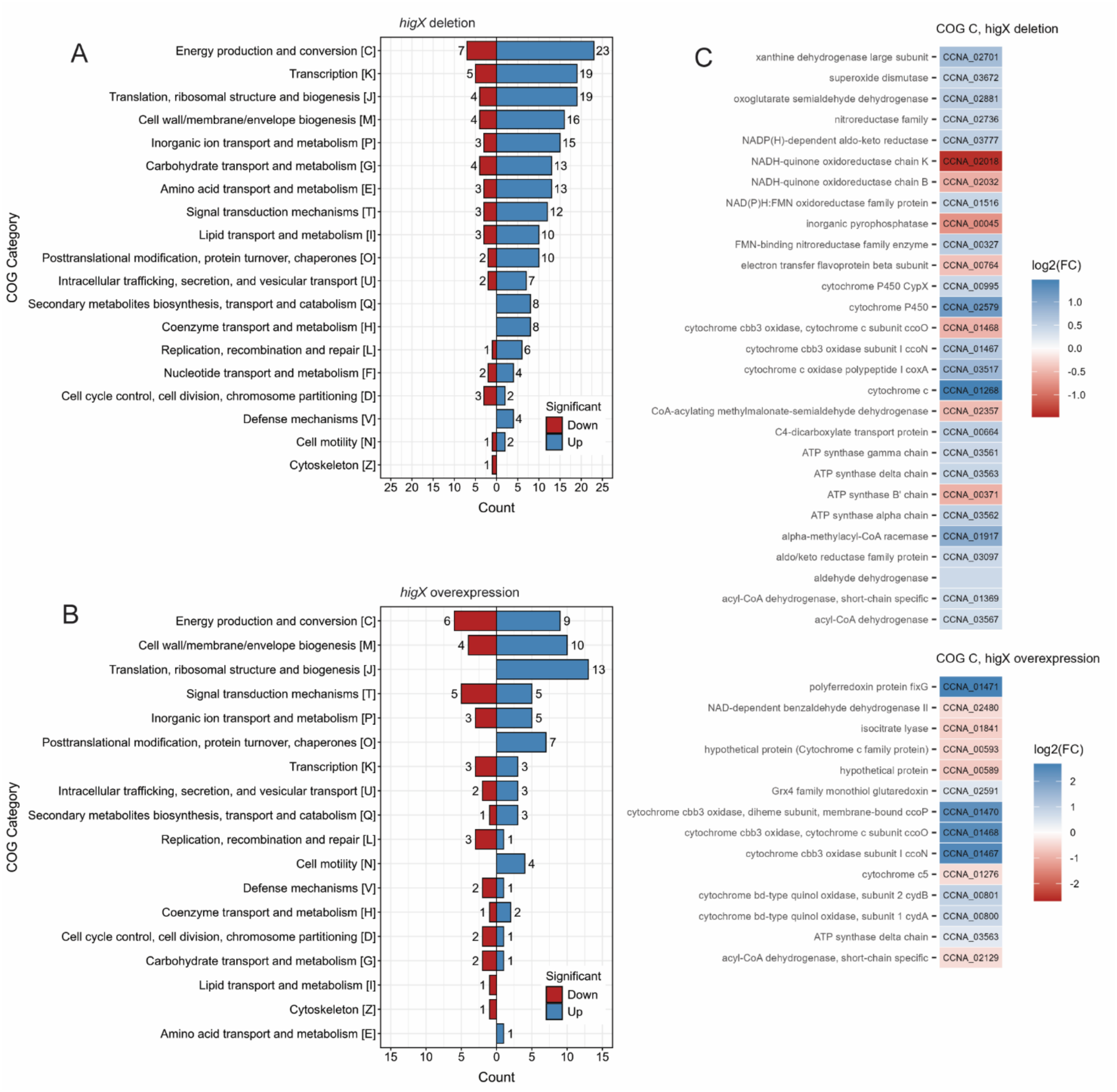
**COG classifications reveal that HigX modulates many energy metabolism proteins.** Classification by COG category of all the differentially expressed proteins from the *higX* deletion comparison (A) and the *higX* overexpression comparison (B). Proteins with COG classification S (function not known) were excluded from this plot but are listed in Supplementary Datasets 1 and 2. (C) Heatmap of all the differentially expressed proteins from COG group C (Energy production and conversion) in the *higX* deletion and overexpression comparisons. Note that one tile in the upper heatmap is missing a locus tag (CCNA number) because two proteins in the dataset were annotated as “aldehyde dehydrogenase”. These were CCNA_03695 (overexpressed with log2(FC) = 0.491) and CCNA_00424 (overexpressed with log2(FC) = 0.431). The tile represents CCNA_00424.

To detect enrichment of specific pathways within the broader COG groups, we performed GO term enrichment analysis on the differentially abundant protein lists from the deletion and overexpression experiments (Figure 3). Similar to the COG classifications, we observed larger numbers of differentially abundant proteins with significant GO term enrichment in the *higX* deletion condition relative to WT, suggesting larger effect sizes for *higX* deletion than for overexpression. Biological processes with GO term enrichment seen in the *higX* deletion strain included several that are associated with aerobic respiration, including electron transport-coupled proton transport, proton motive force-driven ATP synthesis, and cytochrome complex assembly. The *higX* overexpression strain showed enrichment in proton motive force-driven ATP synthesis proteins and in aerobic electron transport chain, while also showing enrichment in transmembrane transport and siderophore transport proteins. Cellular component GO term enrichment was dominated by ribosomal large subunit proteins in both conditions, consistent with the COG group J (Translation) observations (Figure S2). Molecular function GO terms enriched in our datasets were also associated with aerobic respiration, including heme binding, ATP synthase activity and electron transfer activity. Therefore, abnormal levels of *higX* in the cell, whether by deletion or overexpression, leads to pathway-level changes in aerobic respiration, translation, and membrane transport.

**Figure 3.**
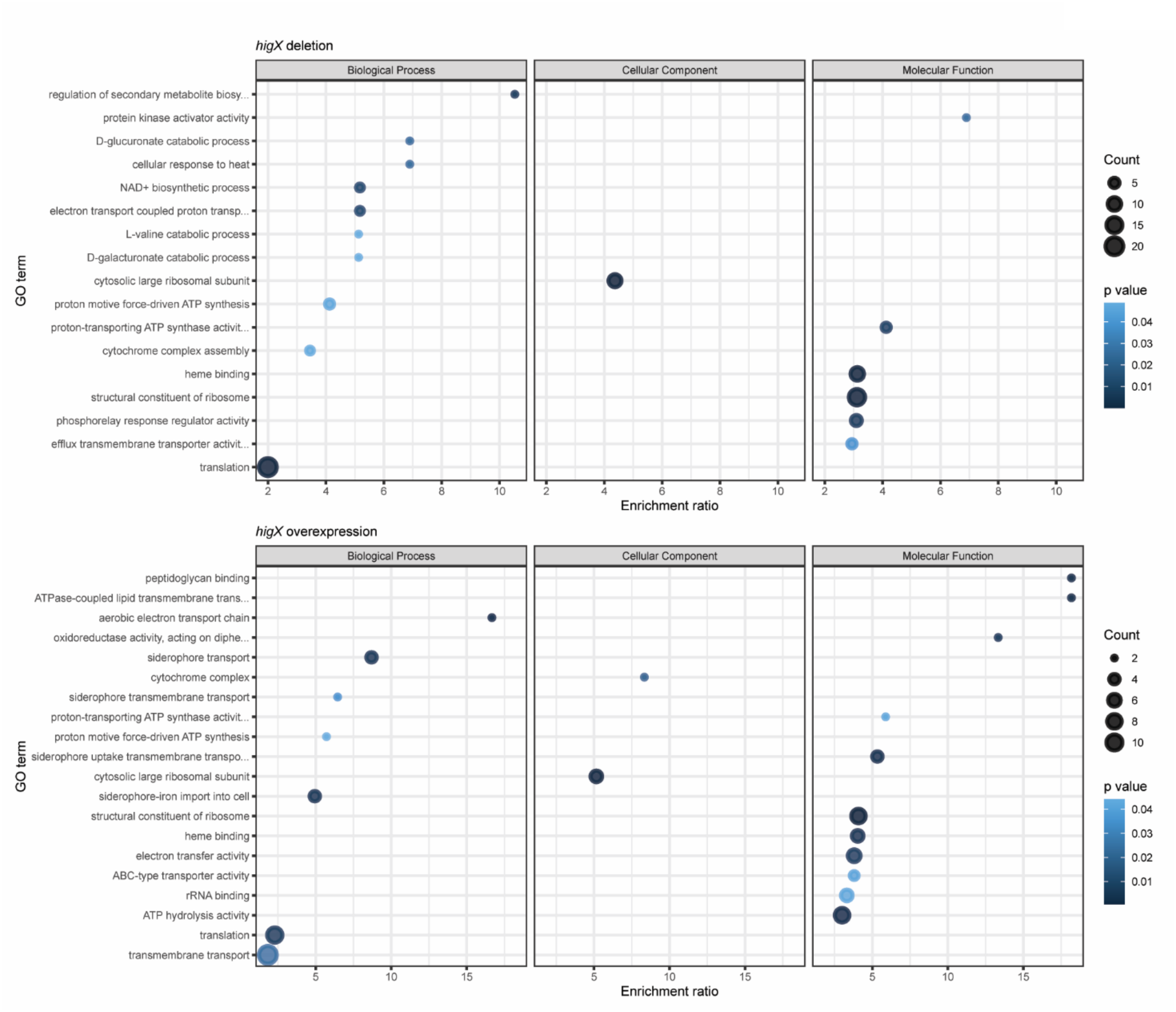
GO term enrichment of the differentially abundant proteins during higX overexpression or deletion reveals clusters of associations with ATP synthesis and cytochrome complexes. Bubble plots of the differentially abundant proteins showing significantly enriched (p < 0.05) GO terms on the vertical axis, the enrichment ratio on the horizontal axis and the absolute counts of differentially abundant proteins as bubble size. Enrichment ratio is defined as “observed significantly changed/expected”. Note that the analysis is performed on all significantly changed proteins, without grouping upregulated and downregulated proteins separately.

### HigX-dependent proteins cluster in the FixLJ-FixK regulon

While the COG and GO term functional classifications of differentially abundant proteins was useful for identifying broad biological processes affected by HigX, it did not provide sufficient resolution to pinpoint specific effects. We therefore examined the differentially abundant proteins for patterns in their genomic organization. In particular, we looked for clusters of adjacent locus tags that might indicate coordinated changes within operons or regulons. This inspection revealed a striking enrichment and depletion of proteins belonging to the FixLJ–FixK regulon (Figure 4). This group of genes comprises four operons encoding different cytochrome complexes which function as the terminal oxidases of the aerobic electron transport chain, two with low affinity for oxygen and two with high affinity, in addition to the transcriptional regulators FtrA and FtrB. When the regulon is transcriptionally induced by activation of the FixLJ two-component system during oxygen deprivation, the response regulator FixJ activates production of the downstream transcription factor FixK, which upregulates the high-affinity terminal oxidases encoded by the “*cco”* and “*cyd”* operons and represses the low-affinity terminal oxidases of the “*cox*” and “*qox*” operons ^10^.

**Figure 4.**
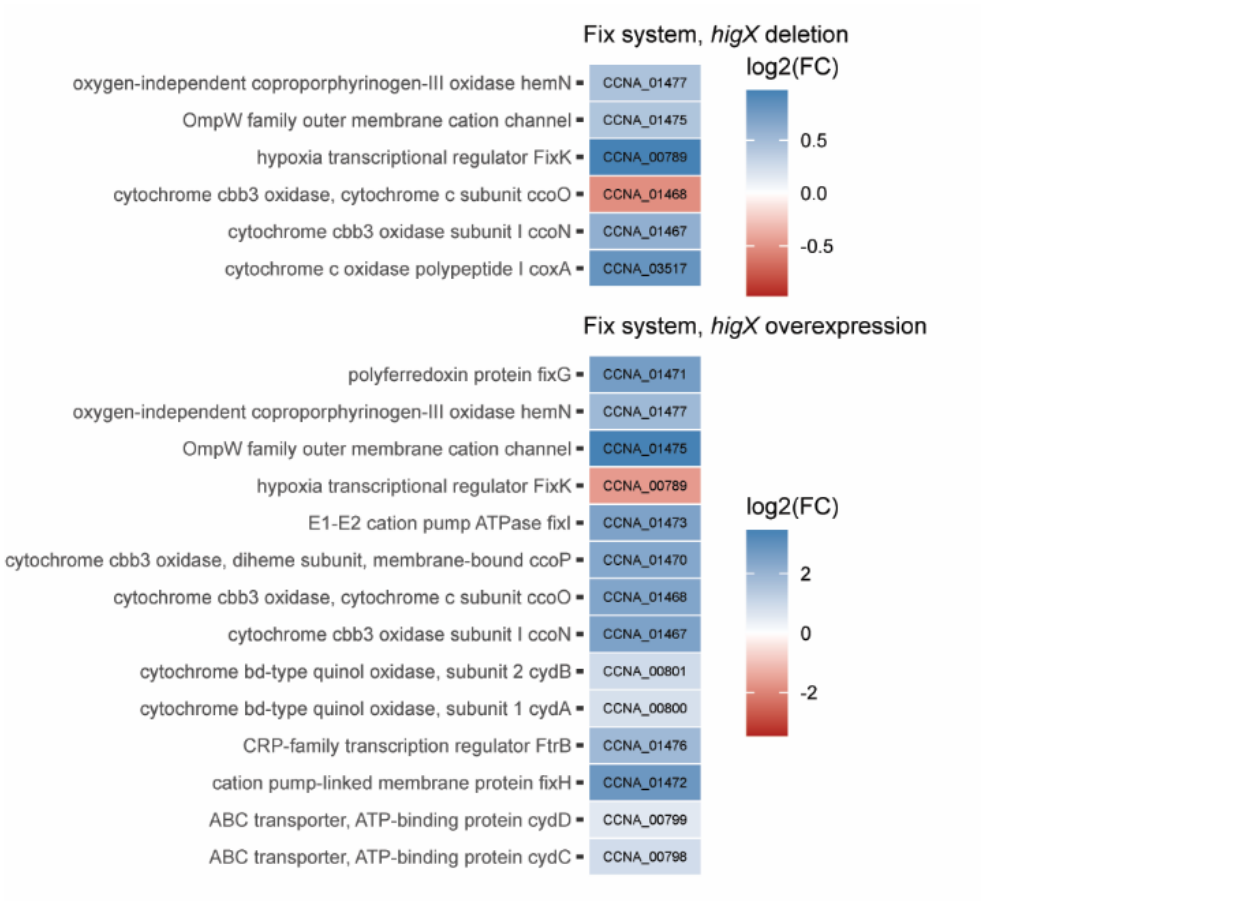
**The Fix system proteins form a cluster among HigX-regulated proteins.** Heatmap of all the Fix system proteins found among the significantly enriched or depleted proteins in the *higX* deletion (upper panel) or *higX* overexpression comparison (lower panel). Fix system proteins that were not significantly changed in these conditions are not shown.

In the pMT335-*higX* vs pMT335 comparison (Supplementary Dataset S1), most of the proteins encoded within the *cco* operon were found to be significantly enriched, with the exceptions of CcoQ and FixS. The Cyd proteins, which are encoded on two divergent operons, were also determined to be significantly enriched, while the three proteins encoded upstream of *cydD* and *cydC* were not significantly altered. The oxygen-sensing two-component system FixLJ showed no significant change in protein abundance. Regarding the *qox* operon, only Surf1 and CCNA_1846 (a putative histidine kinase of unknown function) displayed a significant change (depletion). For the *cox* and *cyc* operons, no significant change was observed. Of the remaining proteins of the FixLJ–FixK regulon that do not encode cytochrome complexes, FtrB, HemN and OmpW displayed significant enrichment. Finally, we observed a significant depletion of the transcription factor FixK.

In the *ΔhigX* vs WT comparison (Supplementary Dataset S2), fewer Fix system proteins changed than we had observed in the pMT335-*higX* vs pMT335 dataset. Only six proteins from this regulon were found to be differentially expressed, with FixK, CcoN, CoxA, OmpW, and HemN being enriched and CcoO being depleted. The remaining proteins of the FixLJ–FixK regulon showed no significant change in their expression. Notably, the FixK transcription factor was the only protein observed to be reciprocally changed in the two proteomics experiments (enriched by *higX* deletion and depleted by *higX* overexpression) and to also possess a HigX binding peak in the ChIP-Seq dataset. However, the enrichment of many of the FixK-induced proteins from the high oxygen affinity terminal oxidases (encoded by the *cco* and *cyd* operons) under *higX* overexpression, which simultaneously depletes FixK, suggests that HigX is capable of regulating certain segments of the FixLJ–FixK regulon independently of FixK, even if this is only seen under a probable non-physiological overexpression level. Taken together, the proteomics data show significant HigX-dependent changes in the FixK regulon, especially in the terminal oxidase cytochrome complexes of the electron transport chain.

### HigX binds to regulatory regions within the Fix system without directly affecting transcription from them

Given the proteomic indications that HigX influences a subset of pathways associated with the FixLJ–FixK regulon, we next asked whether HigX directly binds to specific genomic regions to exert its effects. Thus, we examined our existing ChIP-Seq dataset of HigX DNA-binding sites across the *Caulobacter* genome (and their associated COG categories) to assess whether any of the differentially abundant proteins identified in the MS dataset could be explained by their direct transcriptional regulation by HigX.

In our previous analysis ^21^, we had determined that the most over-represented COG categories among the locus tags assigned to the ChIP-Seq peak summits were Cell wall/membrane/envelope biogenesis [M] and Energy production and conversion [C], similarly to both proteomics datasets. To quantify the extent of the overlap of HigX-bound regions with HigX-dependent proteins, we compared the ChIP-Seq data with each of the proteomic datasets individually. The comparison of the *higX* deletion proteomics with the ChIP-Seq showed that only 46 locus tags were shared between both datasets while 275 were unique to the proteomics data and 541 to the ChIP-Seq (Figure S3A). Comparing the overlap of the *higX* overexpression dataset with the ChIP-Seq, we found that they shared 23 unique locus tags with 135 unique to the proteomics data and 564 to the ChIP-Seq (Figure S3B). Distribution of the shared locus tags observed in both proteomics and ChIP-Seq between COG groups matched what we had observed in the whole datasets considered individually, with the most frequent observations in groups C, M, J and P (Table 2). Hence, a large amount of the HigX-dependent changes in the proteome are likely to be through indirect regulatory mechanisms rather than direct promoter regulation.

**Table 2.** Comparative analysis of ChIP-seq and proteomics overlap data by COG categories.

| **MS dataset compared with ChIP-Seq:** | ***pMT335-higX vs pMT335*** | **Δ*higX* vs WT** |
| **COG category** | **Count** | **Count** |
|---|---|---|
| Translation, ribosomal structure and biogenesis [J] | 4 | 8 |
| Transcription [K] |  | 1 |
| Replication, recombination and repair [L] | 1 |  |
| Cell cycle control, cell division, chromosome partitioning [D] |  | 2 |
| Signal transduction mechanisms [T] | 3 | 4 |
| Cell wall/membrane/envelope biogenesis [M] | 1 | 4 |
| Cell motility [N] | 1 | 1 |
| Posttranslational modification, protein turnover, chaperones [O] | 2 | 2 |
| Energy production and conversion [C] | 3 | 5 |
| Carbohydrate transport and metabolism [G] |  | 3 |
| Amino acid transport and metabolism [E] | 1 | 1 |
| Coenzyme transport and metabolism [H] | 1 | 1 |
| Lipid transport and metabolism [I] |  | 1 |
| Inorganic ion transport and metabolism [P] | 1 | 4 |
| Secondary metabolites biosynthesis, transport and catabolism [Q] |  | 1 |
| Function unknown [S] | 4 | 4 |
| Unassigned (no COG) | 1 | 4 |
| Total | 23 | 46 |

Consistent with a primary role for indirect regulation, further inspection of the shared locus tags showed that only a few of them were the same genes encoding the previously found differentially abundant proteins associated with the FixLJ–FixK regulon. However, we suspected that this was an effect of only considering the nearest gene to the peak summit prior to COG annotation. Meaning, that operons and divergent or convergent genes are not accounted for. Thus, we manually inspected the genomic landscape of the ChIP-seq peaks. From this manual curation, we were able to determine that several of the peaks within the ChIP-seq dataset were located upstream of operons containing genes associated with the FixLJ–FixK regulon. Specifically, the *cco, cyd,* and *cox* operons contained significant and well-defined HigX peaks upstream of their coding sequence (Figure 5, left column), although when compared with the *higX* overexpression proteomics data, only proteins belonging to the *cco* and *cyd* operons were differentially abundant. To investigate the effect of HigX on these promoters *in vivo*, we constructed beta-galactosidase promoter-reporter plasmids for each of the terminal oxidase operons (taking P*_cydDC_* as representative of the *cyd* operon, where *cydBA* and *cydDC* are divergent genes) and tested their activity in the *higX* deletion mutant and during overexpression of *higX* or *fixK*. Surprisingly, no significant difference in activity was seen for any of the promoters during either overexpression or deletion of *higX* (Figure 5, middle and right columns). However, we observed that *fixK* overexpression had a very strong and specific effect on the high-affinity terminal oxidase promoters. The P_cco_-lacZ and P_cydDC_-lacZ reporters had very low basal activity in the empty vector control strains, which increased by approximately 10-fold for P*_cco_* and 8-fold for P*_cydDC_* in the *fixK* overexpression strain (Figure 5A, B). In contrast, the basal level of activity of P*_coxBA_* and P*_qoxBA_*, encoding the low-affinity oxidases, was very high and similar to the *fixK*-induced level for the high-affinity terminal oxidase genes. Neither *higX* or *fixK* overexpression had any effect on activity of the *coxBA* or *qoxBA* promoters, either positive or negative (Figure 5C, D). Therefore, the primary effect of FixK overproduction (here induced by plasmid-based overexpression, but also likely to happen during oxygen deprivation) is to increase production and incorporation of the high-affinity oxidase complexes into the electron transport chain in addition to the low affinity oxidases, but not to replace them.

**Figure 5.**
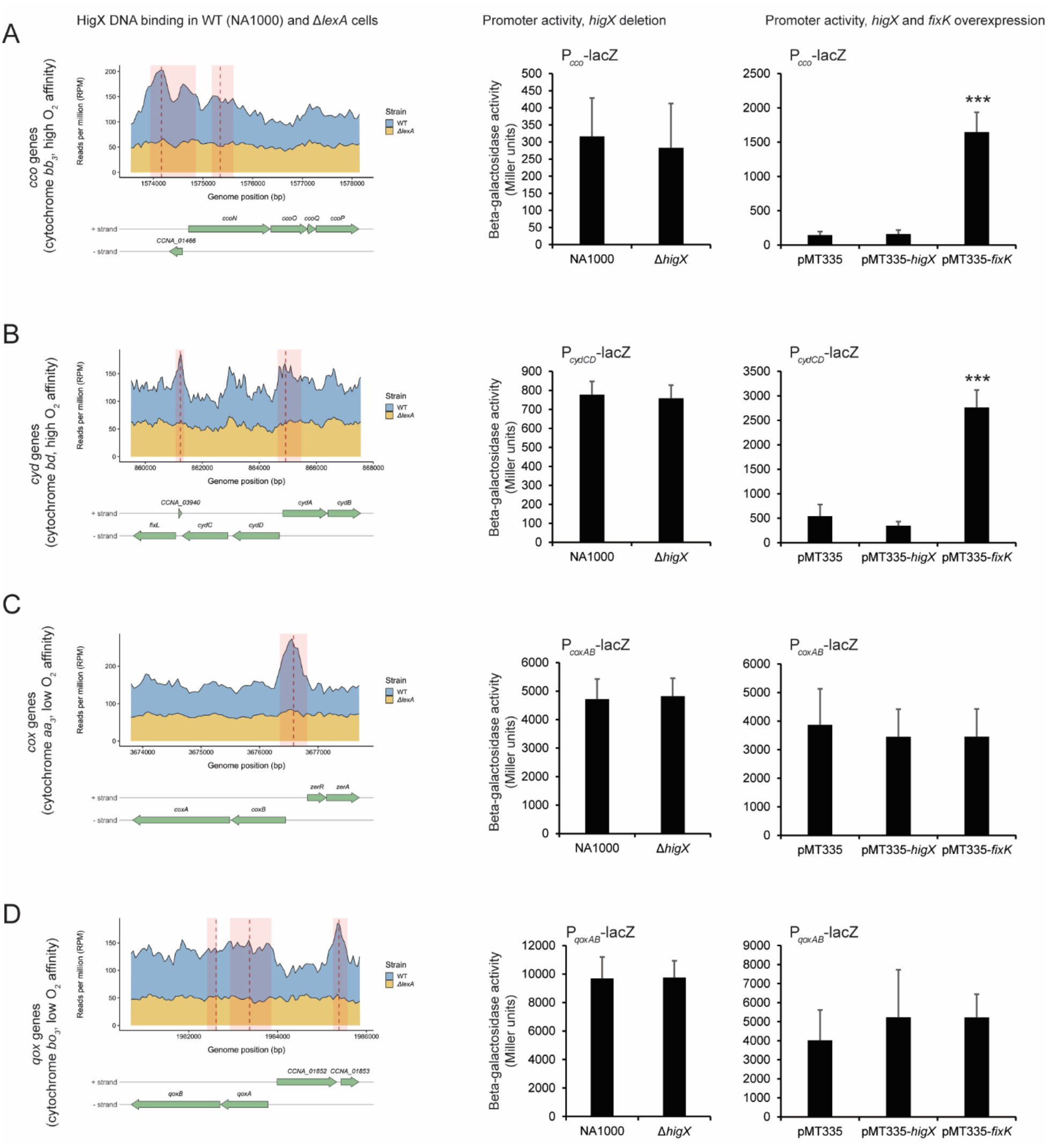
HigX is present at the promoters of FixK target genes. HigX binding profiles and beta-galactosidase activity of the promoters of the *cco* genes (A), the *cydABCD* genes (B), the *coxAB genes* (C) and the *qoxAB* genes (D). The columns show ChIP-Seq peaks for HigX binding in NA1000 (left), promoter-reporter activity in NA1000 compared to Δ*higX* (middle) and promoter-reporter activity in HigX and FixK overexpression strains induced by 50 µM vanillate compared to empty vector control (right). The ChIP peak summits are indicated by red dotted lines. The numbers in blue or red below certain genes indicate if they are enriched (blue) or depleted (red) when HigX is overexpressed. *** indicates p < 0.001 statistical significance as assessed by unpaired 2-sample T test. Error bars indicate the standard deviation.

While the *fixKT* region had also possessed a significant HigX peak in the ChIP-Seq dataset, and FixK was found to be significantly depleted upon HigX overexpression, the structure and location of this peak was unusual. Instead of the sharp peaks precisely located at intergenic regions that we had observed for the other HigX binding sites (Figure 5), the *fixKT*-associated peak covered a wide region and had two apparent summits (Figure 6A). The main summit was not located at the *fixKT* intergenic region, but instead within the coding region of the gene downstream of *fixK* (CCNA_00788), and a second sub-peak (or shoulder) which overlapped with the coding region of *fixK*. This atypical peak appearance was probably not compatible with direct transcriptional regulation of *fixK* by HigX. To test this possibility, we cloned the intergenic region in both orientations to obtain P*_fixK_*-lacZ and P*_fixT_*-lacZ reporters and tested for effects of *higX* deletion and of *higX* or *fixK* overexpression, as before. We observed that *higX* deletion and overexpression did not affect activity of the *fixK* or *fixT* promoters, and that FixK overexpression did, as expected, positively regulate the *fixT* promoter but not its own (Figure 6B, 6C). Therefore, HigX is not downregulating FixK by direct transcriptional repression.

**Figure 6.**
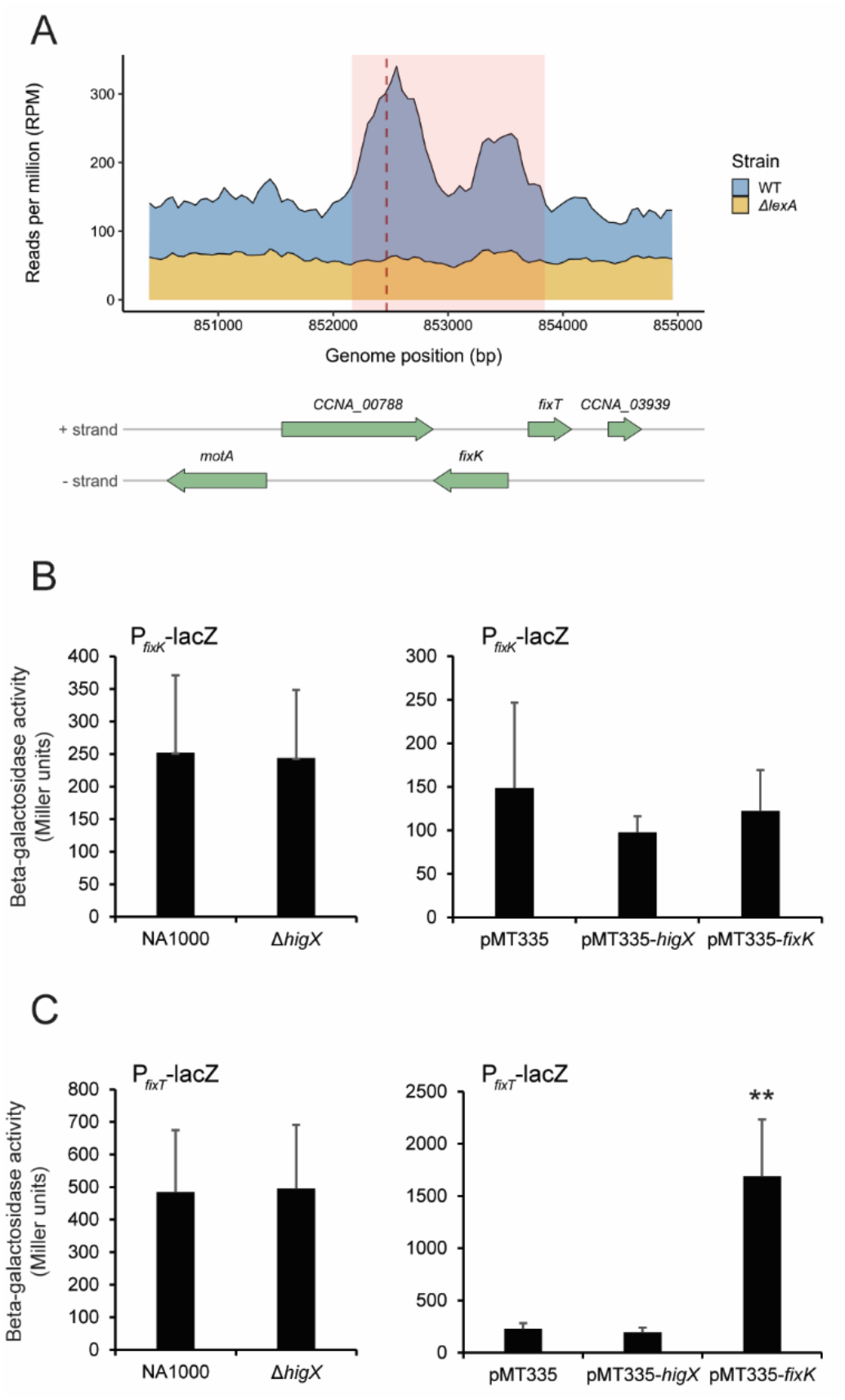
**HigX does not transcriptionally regulate FixK or FixT.** (A) HigX binding profiles at the *fixK*-adjacent region with flanking genes. (B) Beta-galactosidase promoter-reporter activity of the *fixK* promoter during *higX* deletion or *higX* and *fixK* overexpression. (C) Beta-galactosidase promoter-reporter activity of the *fixT* promoter during *higX* deletion or *higX* and *fixK* overexpression. ** indicates p < 0.01 statistical significance as assessed by unpaired 2-sample T test.

The unexpected HigX peak summit inside the CCNA_00788 gene suggested a hypothesis that HigX might upregulate an un-annotated inhibitory small RNA that post-transcriptionally inhibits *fixK*, accounting for the 0.32 x reduced abundance of FixK when HigX was overexpressed. To test this possibility, we cloned the region spanning the summit peak in both orientations upstream of the LacZ reporter (Figure S4A) in order to assess whether this region had any intrinsic promoter activity. However, although this region did show a low level of promoter activity, based on the LacZ readout, no HigX-dependent regulatory activity was observed (Figure S4B, S4C). Therefore, our data do not support that this HigX peak is associated with any un-annotated primary transcript that participates in regulation of FixK. However, the strong reciprocal effect of *higX* overexpression and deletion on the FixK protein argues that HigX negatively regulates *fixK* by an undefined but transcription-independent mechanism. Taken together, our data show that HigX has multiple post-transcriptional effects on energy-related proteins, with one of the most important appearing to be its oxygen-independent negative regulation of FixK.

## Discussion

By pairing quantitative proteomics analysis with our existing ChIP-Seq data for the enigmatic transmembrane regulator HigX, we have discovered that it plays an unexpected regulatory role in the Fix system for detecting and reacting to oxygen starvation, as well as other pathways involved in aerobic respiration. Manipulating HigX levels by deletion or overexpression led to alterations in several of the Fix system proteins (six proteins changed by *higX* deletion, 14 changed by overexpression), in addition to other proteins involved in energy transduction and the cell envelope. Within the Fix system proteins, we only observed reciprocal effects for FixK (enriched in *higX* deletion, depleted in *higX* overexpression) and CcoO (depleted in *higX* deletion, enriched in *higX* overexpression) that could suggest direct regulation by HigX. However, there were some instances of proteins that were significantly changed in both conditions but in the same direction, for example HemN, OmpW and CcoN which were all enriched in both conditions. This suggests that rather than direct regulation by HigX, these proteins are changing abundance as a compensatory response to disruption of the normal level of HigX in the cell.

In a previous study ^21^ we observed that native HigX levels in *Caulobacter crescentus* NA1000 are so low that they required mass spectrometry to quantify them, while only the strain overexpressing HigX from the pMT335 vector could produce sufficient HigX to observe it by western blotting with a specific antibody (the same antibody as used for ChIP-Seq). However, since we observed differential abundance for more than 300 proteins in our *higX* deletion mutant relative to WT, this low level must be physiologically appropriate to regulate its (direct or indirect) targets. At a global level, these targets clustered in the COG categories for energy production and conversion (C) and cell membrane/envelope biogenesis (M), based on the quantitative proteomics analysis and closely matching the COG distribution of the HigX ChIP-Seq peaks. *Caulobacter* is an obligate aerobe that generates energy exclusively through aerobic respiration, meaning that energy production and conversion is also tightly linked to the cell membrane since this is the location of the electron transport chain components. From this perspective, it is logical that a membrane-anchored regulator should influence these processes, since it directly interacts with the membrane environment where these processes happen and could potentially sense alterations to it.

It is not currently known what the nature of these alterations might be, nor whether the response to it involves increasing or decreasing HigX activity. However, one role for HigX could be in responding to changes in cell shape, particularly filamentation. We previously observed a genome-wide loss of HigX binding to its target sites in the filamentous Δ*lexA* mutant strain, even though HigX protein levels were higher in this strain than in WT ^21^. This observation could indicate that loss of HigX binding or regulatory activity occurs in filamentous cells, possibly through reduced access of the membrane-localised HigX DNA-binding domain to the nucleoid. In this situation we would expect that the proteomic consequence of loss of HigX binding would resemble what we see in the *higX* deletion strain, including upregulation of FixK. Increasing cell size, eg. by filamentation, leads to a corresponding decrease in their surface area to volume ratio and it could be hypothesized that this requires an upregulation of aerobic electron transport chain components in the membrane in order to maintain ATP production at the necessary level, even if the oxygen level is normal. Increasing HigX content in the membrane could disrupt this process by unlinking the dependence of HigX target binding on normal cell shape, because if more molecules of HigX are present in the membrane then target binding will still be possible even if the cells are elongated.

Although the HigX peaks observed at the various Fix system-associated promoters were well defined, statistically significant and resembling peaks which would usually be associated with regulatory influence on those promoters, we did not observe any effect on promoter activity when *higX* was deleted or overexpressed for any of the terminal oxidases, *fixK*, or *fixT*.

This paradox leads to the follow-up question, if HigX is not regulating gene expression directly, why does it bind there? One reason could be that HigX is acting as a membrane tether for the promoter to be activated at an appropriate spatial location for the gene products to be produced, in a similar manner to the *Vibrio cholerae* membrane-linked transcription factor TcpP ^12^. All the FixK-dependent terminal oxidase operons encode genes whose products are ultimately inserted into the inner membrane to participate in aerobic energy generation, so membrane tethering of these loci by HigX could be beneficial in order to maximise efficiency of transcription, translation and insertion (Figure 7). FixK is not a membrane protein, but since it is (i) regulated by FixJ, which is phosphorylated and activated adjacent to the membrane by FixL, and (ii) responsible for upregulation of the *cco* and *cyd* high-affinity oxidase operons, tethering of the *fixK* genomic locus to the membrane could be beneficial for the same reason. In all cases highlighted here, we found that in our HigX ChIP-Seq data from filamentous Δ*lexA* cells, the HigX binding peak was decreased or lost relative to WT (Figure 5, 6A), lending support to our cell shape-dependent spatial regulation hypothesis. It was unexpected that in Δ*higX* cells, we did not observe increased activity of the *cco* or *cyd* high-affinity oxidase promoters as a consequence of the increased protein level of FixK. However, since all our experiments were conducted under normally oxygenated conditions, other hypoxia-dependent factors may have over-ridden FixK here.

**Figure 7.**
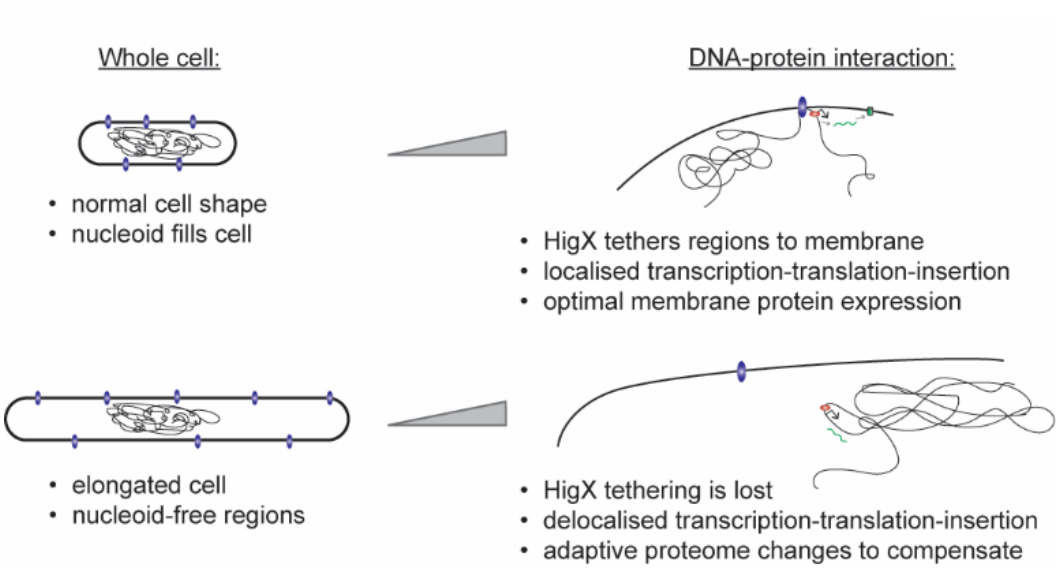
**Model for HigX spatial regulation of proteome expression through locus tethering to the membrane.** HigX is indicated in blue, transcription factor in red and mRNA and protein of the transcription factor’s targets in green. In the filamentous cell it is assumed in this model that the chromosome is not over-replicating, consistent with previous observations in *Caulobacter* cells that have become elongated as part of a stress response ^26^.

It has been observed that some environmental stress conditions lead to filamentation of *Caulobacter* cells, both in lab conditions ^26^ and freshwater lakes ^27^, and that the ability to develop into filamentous cells confers a growth advantage ^27^. In some cases (100 mM NaCl, 4% ethanol), the filamentation was observed as a protective response to cell envelope stress (distinct from the Δ*lexA* mutant which is filamentous due to the chronic activation of the SOS response cell division inhibitor SidA ^28^). Under these circumstances, switching between normal and filamentous morphology could require changes to the composition or amount of the electron transport chain components in order to optimize the metabolic capacity of the cell. Achieving this through HigX-dependent regulation of the Fix system would allow the system to be responsive to cell shape independently of the low-oxygen induction via the FixLJ two-component system. Consistent with this model, it was observed that FixK-dependent genes were induced during carbon starvation in normally aerated cultures, showing that FixK can respond to other stimuli independent of FixLJ oxygen signaling ^29^. FixK is known to be transcriptionally regulated by additional factors than FixJ, including the iron-limitation regulator Fur ^30^ and the iron-sulfur cluster regulator IscR ^31^. Moreover, if cell filamentation increases production of the HigX/FixK-dependent high oxygen affinity terminal oxidases, then the filamentous cell would be “primed” for survival in a microaerobic environment if it should encounter one. This model would also be consistent with the high extent of conservation of HigX among the alpha-proteobacteria, as this taxonomic class contains many members which live in soil or aquatic environments where microaerobic niches are frequently found. Future studies will be required to puzzle out the phenotypic effects of changing HigX activity and to establish its relevance to survival of the free-living alpha-proteobacteria. Moreover, since the pathogenic members of the alpha-proteobacteria encounter microaerobic growth environments every time they form an association with a host cell, clarifying the role of this conserved factor in regulation of the Fix system will contribute to our understanding of how they overcome low oxygen stress and cause disease in their hosts.

## Supplementary Material legends

**Supplementary Figure S1.**
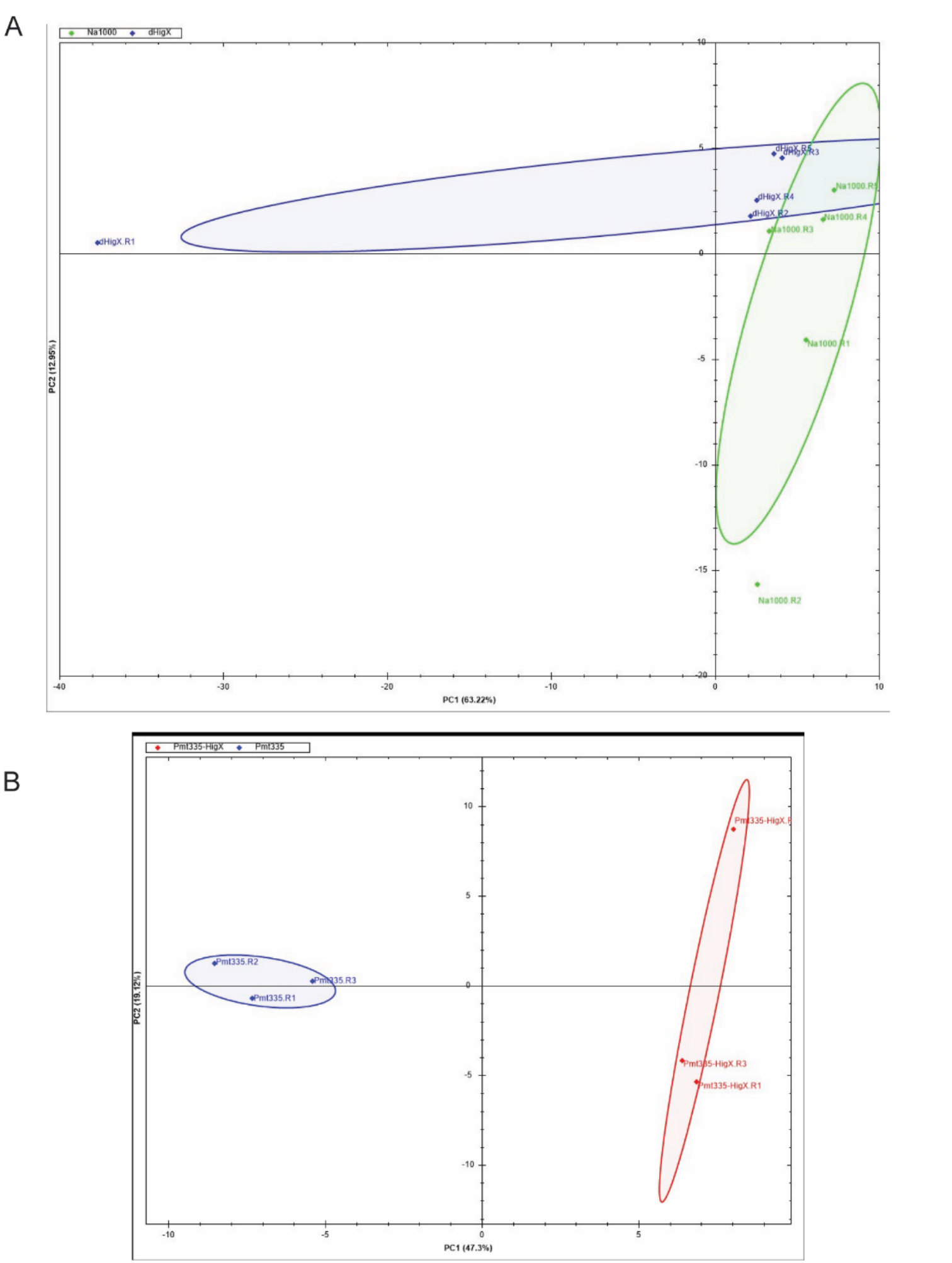
Principal component analysis of ΔhigX and WT proteomes (A) and WT pMT335 (empty vector) and pMT335-higX proteomes (B). Each data point represents one biological replicate, labelled, as R1, R2, etc.

**Supplementary Figure S2.**
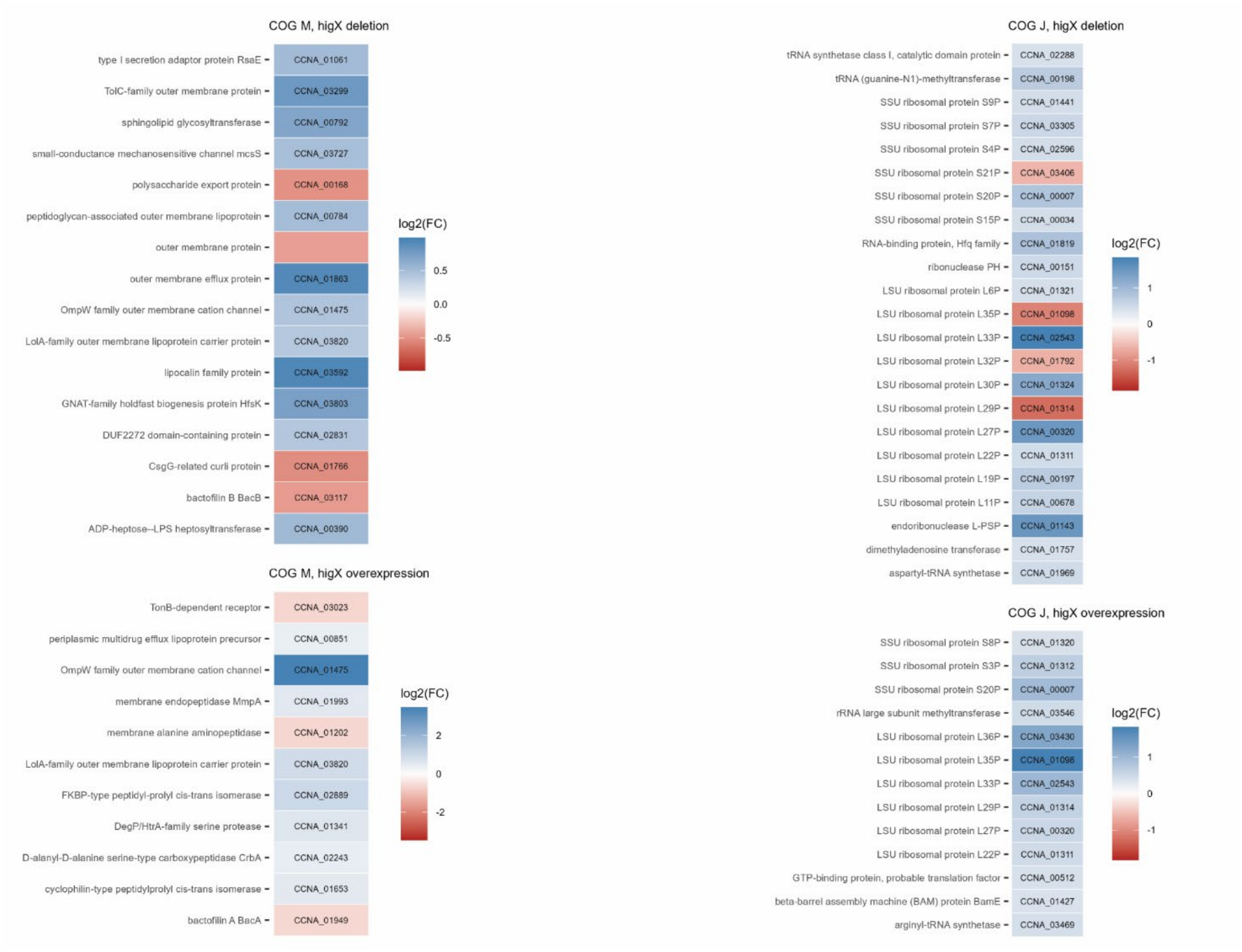
Heatmaps of the significantly differentially abundant proteins in the higX deletion and overexpression comparisons that mapped to COG groups M (left) and J (right). Note that one tile in the COG M heatmap has no locus tag label because three significantly changed proteins in the set were annotated as “outer membrane protein”. The tile represents CCNA_03609, which was downregulated with log2(FC) = -0.446. The other two outer membrane proteins were CCNA_01346 and CCNA_00201, upregulated with log2(FC) = 0.983 and 0.490 respectively.

**Supplementary Figure S3.**
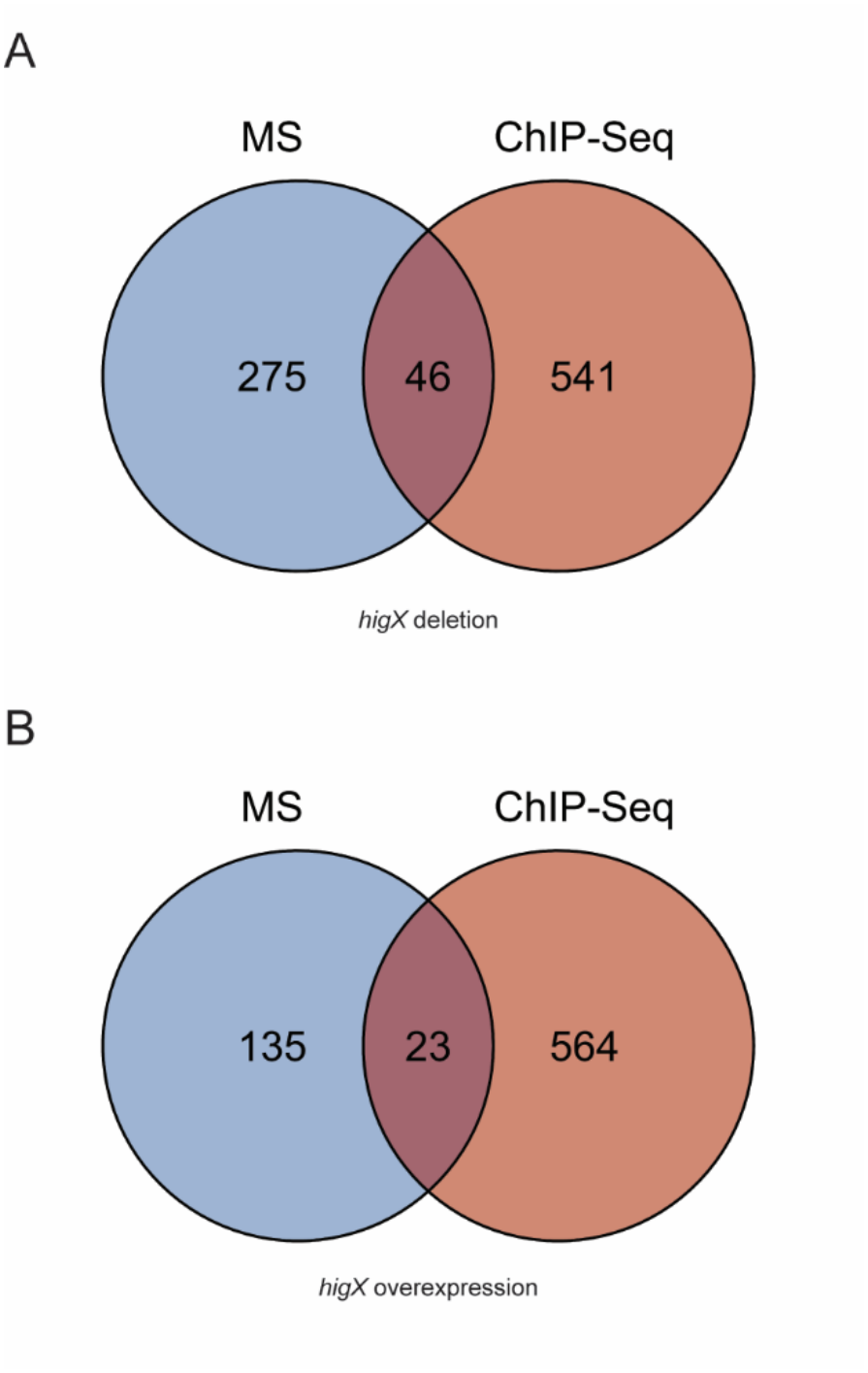
Small subsets of the differentially abundant proteins have HigX promoter binding sites. Overlap of the significantly altered proteins from the proteomics datasets (MS, blue) with the significantly enriched HigX DNA-binding peaks from the HigX ChIP-Seq dataset (ChIP-Seq, red). The higX deletion proteomics is compared to the ChIP-Seq in panel A, and the higX overexpression proteomics is compared to the ChIP-Seq in panel B. See Table 2 for full breakdown of the overlapping subset by COG group.

**Supplementary Figure S4.**
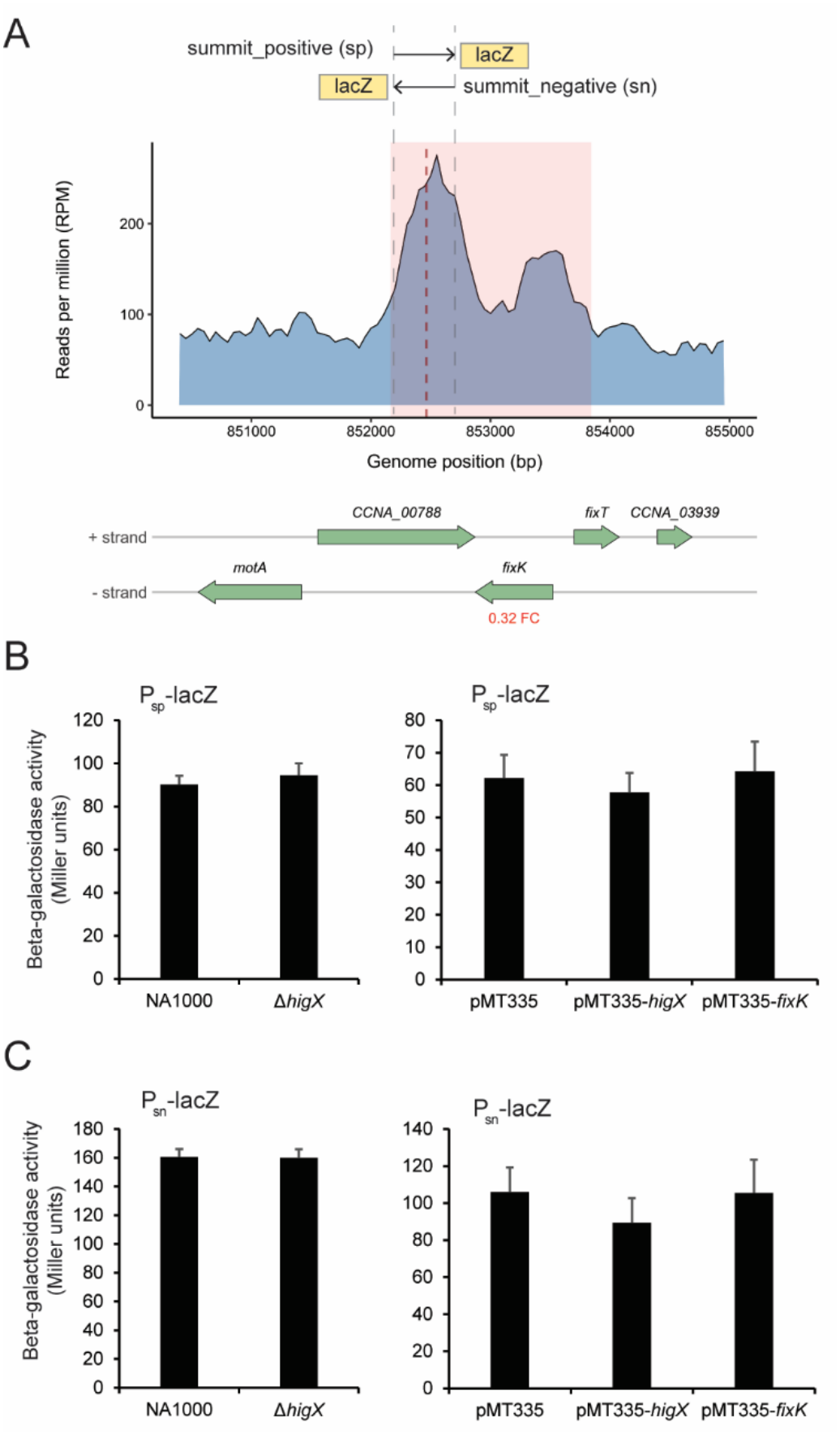
The fixK-adjacent peak for HigX binding in CCNA_00788 is not associated with any HigX-dependent or FixK-dependent regulation. (A) HigX binding profiles at the fixK-adjacent region with flanking genes, also shown in Figure 6A, with the position of the cloned region indicated (approximately to scale). (B) Activity of the lacZ promoter-reporter P_sp_-lacZ (peak region on positive genome strand cloned upstream of lacZ) during higX deletion (left) and higX or fixK overexpression (right). (C) Activity of the lacZ promoter-reporter P_sn_-lacZ (peak region on negative genome strand cloned upstream of lacZ) during higX deletion (left) and higX or fixK overexpression (right).

**Supplementary Table S1.**
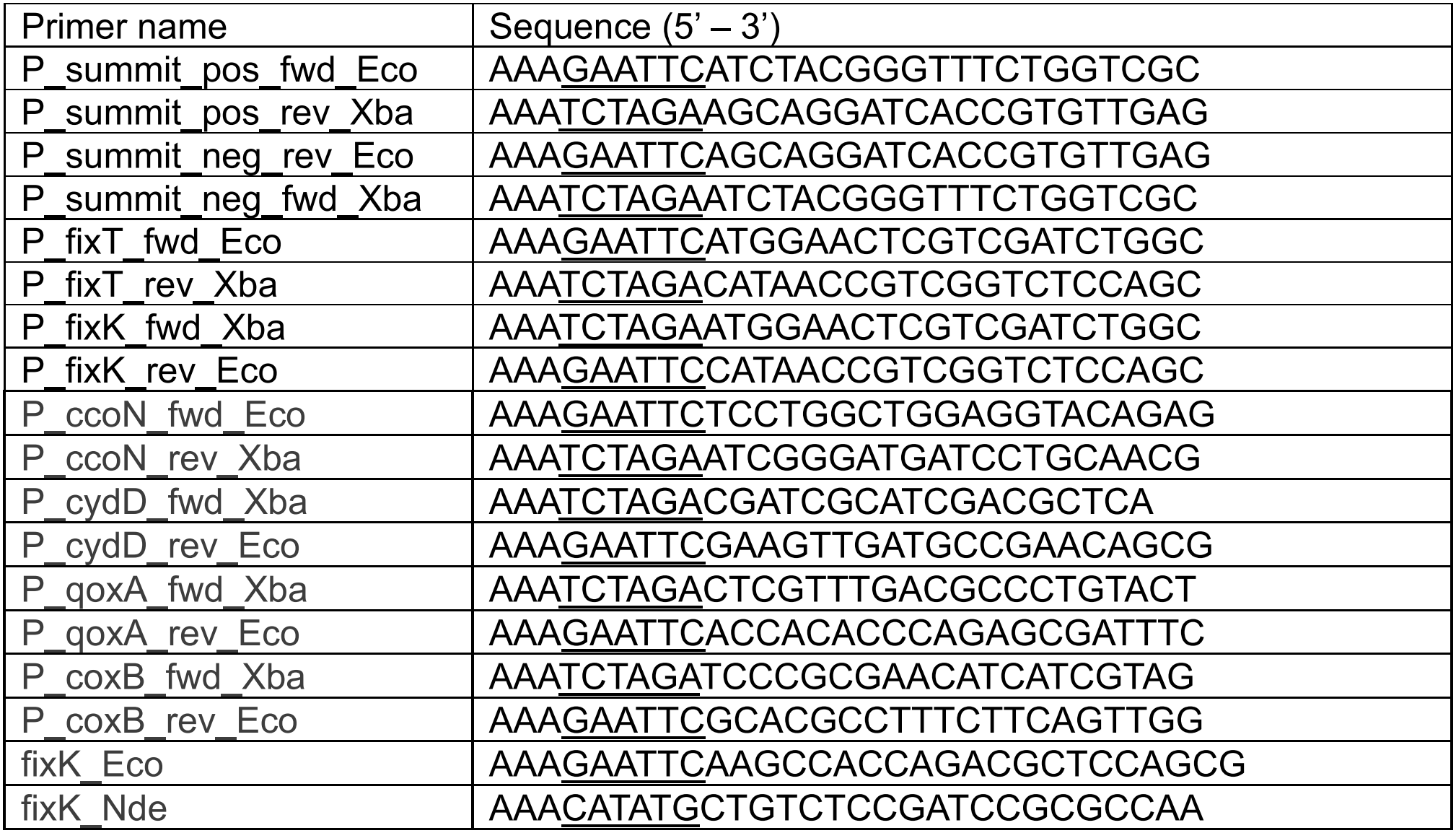
Primers used in this study for PCR and cloning. Restriction enzyme sites are underlined.

**Supplementary Table S2.**
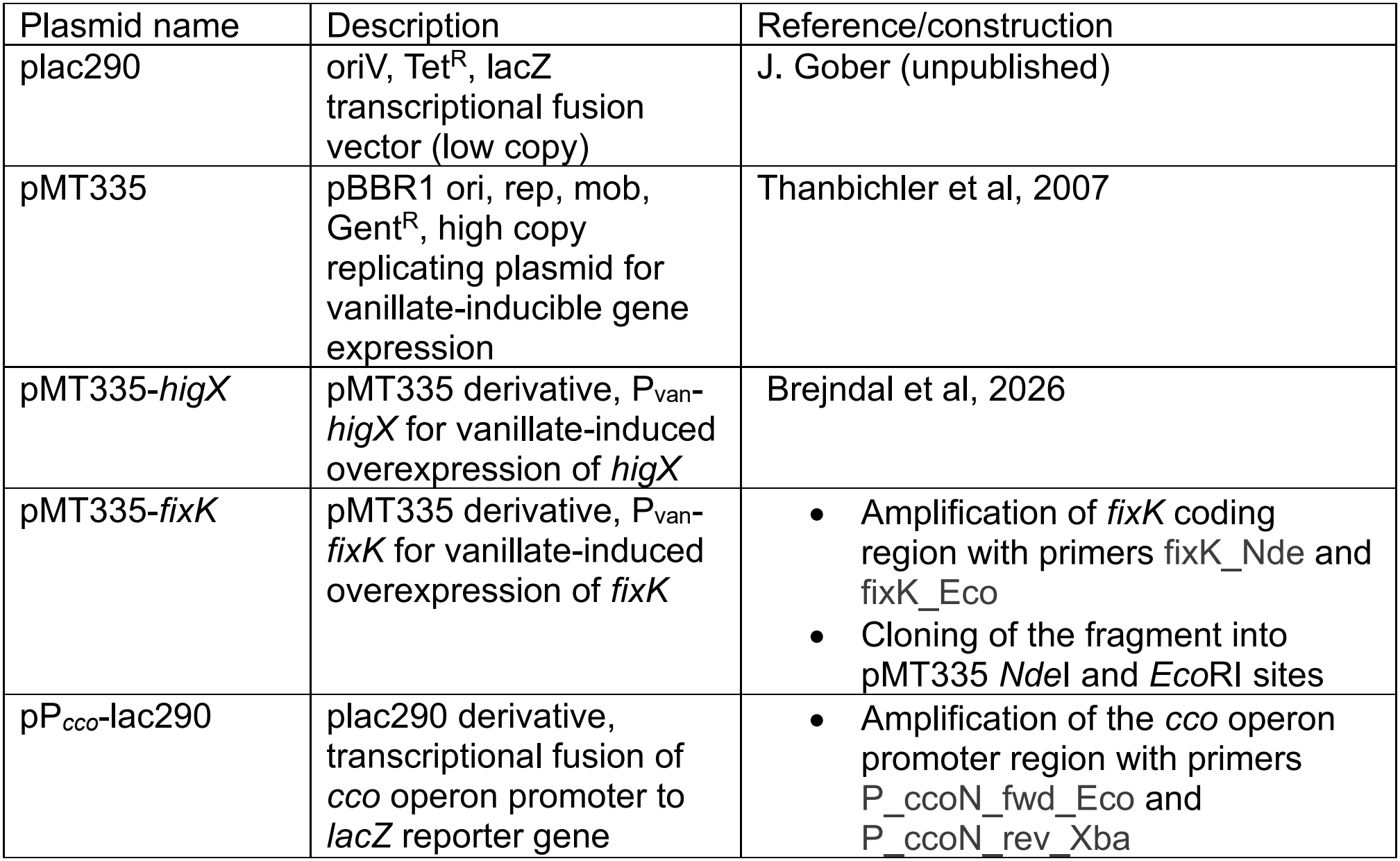
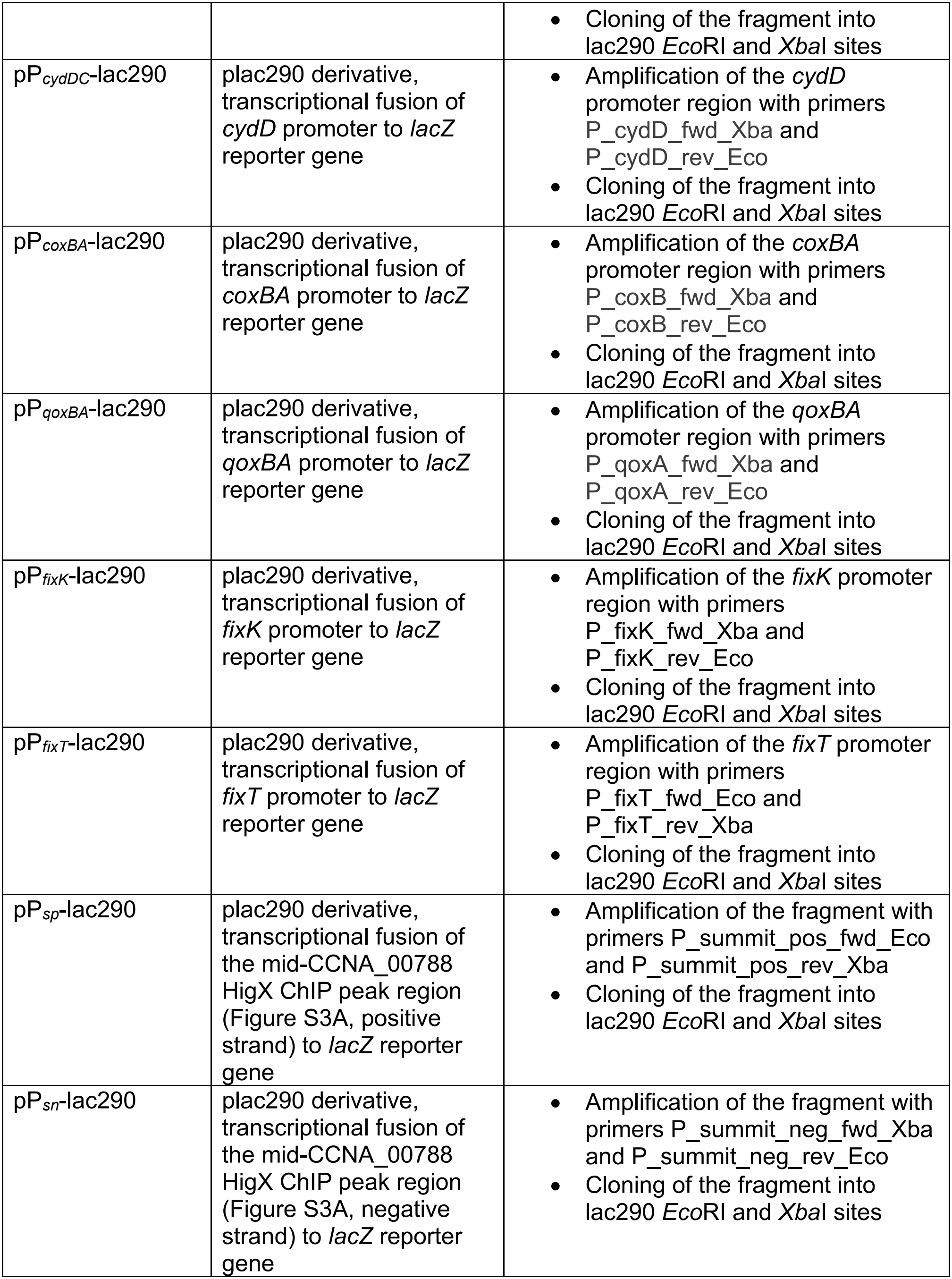
. Plasmids used in this study.

| Plasmid name | Description | Reference/construction |
|---|---|---|
| plac290 | oriV, Tet<sup>R</sup>, lacZ transcriptional fusion vector (low copy) | J. Gober (unpublished) |
| pMT335 | pBBR1 ori, rep, mob, Gent<sup>R</sup>, high copy replicating plasmid for vanillate-inducible gene expression | Thanbichler et al, 2007 |
| pMT335-*higX* | pMT335 derivative, P<sub>van</sub>-*higX* for vanillate-induced overexpression of *higX* | Brejndal et al, 2026 |
| pMT335-*fixK* | pMT335 derivative, P<sub>van</sub>-*fixK* for vanillate-induced overexpression of *fixK* | • Amplification of *fixK* coding region with primers fixK_Nde and fixK_Eco<br>• Cloning of the fragment into pMT335 *Nde*I and *Eco*RI sites |
| pP<sub>*cco*</sub>-lac290 | plac290 derivative, transcriptional fusion of *cco* operon promoter to *lacZ* reporter gene | • Amplification of the *cco* operon promoter region with primers P_ccoN_fwd_Eco and P_ccoN_rev_Xba |
|  |  | • Cloning of the fragment into lac290 *Eco*RI and *Xba*I sites |
| pP<sub>*cydDC*</sub>-lac290 | plac290 derivative, transcriptional fusion of *cydD* promoter to *lacZ* reporter gene | • Amplification of the *cydD* promoter region with primers P_cydD_fwd_Xba and P_cydD_rev_Eco<br>• Cloning of the fragment into lac290 *Eco*RI and *Xba*I sites |
| pP<sub>*coxBA*</sub>-lac290 | plac290 derivative, transcriptional fusion of *coxBA* promoter to *lacZ* reporter gene | • Amplification of the *coxBA* promoter region with primers P_coxB_fwd_Xba and P_coxB_rev_Eco<br>• Cloning of the fragment into lac290 *Eco*RI and *Xba*I sites |
| pP<sub>*qoxBA*</sub>-lac290 | plac290 derivative, transcriptional fusion of *qoxBA* promoter to *lacZ* reporter gene | • Amplification of the *qoxBA* promoter region with primers P_qoxA_fwd_Xba and P_qoxA_rev_Eco<br>• Cloning of the fragment into lac290 *Eco*RI and *Xba*I sites |
| pP<sub>*fixK*</sub>-lac290 | plac290 derivative, transcriptional fusion of *fixK* promoter to *lacZ* reporter gene | • Amplification of the *fixK* promoter region with primers P_fixK_fwd_Xba and P_fixK_rev_Eco<br>• Cloning of the fragment into lac290 *Eco*RI and *Xba*I sites |
| pP<sub>*fixT*</sub>-lac290 | plac290 derivative, transcriptional fusion of *fixT* promoter to *lacZ* reporter gene | • Amplification of the *fixT* promoter region with primers P_fixT_fwd_Eco and P_fixT_rev_Xba<br>• Cloning of the fragment into lac290 *Eco*RI and *Xba*I sites |
| pP<sub>*sp*</sub>-lac290 | plac290 derivative, transcriptional fusion of the mid-CCNA_00788 HigX ChIP peak region (Figure S3A, positive strand) to *lacZ* reporter gene | • Amplification of the fragment with primers P_summit_pos_fwd_Eco and P_summit_pos_rev_Xba<br>• Cloning of the fragment into lac290 *Eco*RI and *Xba*I sites |
| pP<sub>*sn*</sub>-lac290 | plac290 derivative, transcriptional fusion of the mid-CCNA_00788 HigX ChIP peak region (Figure S3A, negative strand) to *lacZ* reporter gene | • Amplification of the fragment with primers P_summit_neg_fwd_Xba and P_summit_neg_rev_Eco<br>• Cloning of the fragment into lac290 *Eco*RI and *Xba*I sites |

**Supplementary Table S3.** Caulobacter crescentus strains used in this study.

| Strain number | Genotype | Reference/construction |
|---|---|---|
| NA1000 | *Caulobacter crescentus* wild type strain | (Evinger & Agabian, 1977) |
| CLK1659 | Δ*higX* | (Brejndal *et al.*, 2025) |
| CLK131 | NA1000 pMT335 | (Kirkpatrick *et al.*, 2016) |
| CLK1664 | NA1000 pMT335-*higX* | (Brejndal *et al.*, 2025) |
| CLK1971 | NA1000 pMT335-*fixK* | Transformation of NA1000 with pMT335-*fixK* |
| CLK1946 | NA1000 pP<sub>*cco*</sub>-lac290 | Transformation of NA1000 with pP<sub>*cco*</sub>-lac290 |
| CLK1947 | Δ*higX* pP<sub>*cco*</sub>-lac290 | Transformation of CLK1659 with pP<sub>*cco*</sub>-lac290 |
| CLK1948 | NA1000 pMT335 pP<sub>*cco*</sub>-lac290 | Transformation of CLK131 with pP<sub>*cco*</sub>-lac290 |
| CLK1949 | NA1000 pMT335-*higX* pP<sub>*cco*</sub>-lac290 | Transformation of CLK1664 with pP<sub>*cco*</sub>-lac290 |
| CLK1950 | NA1000 pMT335-*fixK* pP<sub>*cco*</sub>-lac290 | Transformation of CLK1971 with pP<sub>*cco*</sub>-lac290 |
| CLK1951 | NA1000 pP<sub>*cydDC*</sub>-lac290 | Transformation of NA1000 with pP<sub>*cydDC*</sub>-lac290 |
| CLK1952 | Δ*higX* pP<sub>*cydDC*</sub>-lac290 | Transformation of CLK1659 with pP<sub>*cydDC*</sub>-lac290 |
| CLK1953 | NA1000 pMT335 pP<sub>*cydDC*</sub>-lac290 | Transformation of CLK131 with pP<sub>*cydDC*</sub>-lac290 |
| CLK1954 | NA1000 pMT335-*higX* pP<sub>*cydDC*</sub>-lac290 | Transformation of CLK1664 with pP<sub>*cydDC*</sub>-lac290 |
| CLK1955 | NA1000 pMT335-*fixK* pP<sub>*cydDC*</sub>-lac290 | Transformation of CLK1971 with pP<sub>*cydDC*</sub>-lac290 |
| CLK1961 | NA1000 pP<sub>*coxBA*</sub>-lac290 | Transformation of NA1000 with pP<sub>*coxBA*</sub>-lac290 |
| CLK1962 | Δ*higX* pP<sub>*coxBA*</sub>-lac290 | Transformation of CLK1659 with pP<sub>*coxBA*</sub>-lac290 |
| CLK1963 | NA1000 pMT335 pP<sub>*coxBA*</sub>-lac290 | Transformation of CLK131 with pP<sub>*coxBA*</sub>-lac290 |
| CLK1964 | NA1000 pMT335-*higX* pP<sub>*coxBA*</sub>-lac290 | Transformation of CLK1664 with pP<sub>*coxBA*</sub>-lac290 |
| CLK1965 | NA1000 pMT335-*fixK* pP<sub>*coxBA*</sub>-lac290 | Transformation of CLK1971 with pP<sub>*coxBA*</sub>-lac290 |
| CLK1956 | NA1000 pP<sub>*qoxBA*</sub>-lac290 | Transformation of NA1000 with pP<sub>*qoxBA*</sub>-lac290 |
| CLK1957 | Δ*higX* pP<sub>*qoxBA*</sub>-lac290 | Transformation of CLK1659 with pP<sub>*qoxBA*</sub>-lac290 |
| CLK1958 | NA1000 pMT335 pP<sub>*qoxBA*</sub>-lac290 | Transformation of CLK131 with pP<sub>*qoxBA*</sub>-lac290 |
| CLK1959 | NA1000 pMT335-*higX* pP<sub>*qoxBA*</sub>-lac290 | Transformation of CLK1664 with pP<sub>*qoxBA*</sub>-lac290 |
| CLK1960 | NA1000 pMT335-*fixK* pP<sub>*qoxBA*</sub>-lac290 | Transformation of CLK1971 with pP<sub>*qoxBA*</sub>-lac290 |
| CLK1941 | NA1000 pP<sub>*fixK*</sub>-lac290 | Transformation of NA1000 with pP<sub>*fixK*</sub>-lac290 |
| CLK1942 | Δ*higX* pP<sub>*fixK*</sub>-lac290 | Transformation of CLK1659 with pP<sub>*fixK*</sub>-lac290 |
| CLK1943 | NA1000 pMT335 pP<sub>*fixK*</sub>-lac290 | Transformation of CLK131 with pP<sub>*fixK*</sub>-lac290 |
| CLK1944 | NA1000 pMT335-*higX* pP<sub>*fixK*</sub>-lac290 | Transformation of CLK1664 with pP<sub>*fixK*</sub>-lac290 |
| CLK1945 | NA1000 pMT335-*fixK* pP<sub>*fixK*</sub>-lac290 | Transformation of CLK1971 with pP<sub>*fixK*</sub>-lac290 |
| CLK1936 | NA1000 pP<sub>*fixT*</sub>-lac290 | Transformation of NA1000 with pP<sub>*fixT*</sub>-lac290 |
| CLK1937 | Δ*higX* pP<sub>*fixT*</sub>-lac290 | Transformation of CLK1659 with pP<sub>*fixT*</sub>-lac290 |
| CLK1938 | NA1000 pMT335 pP<sub>*fixT*</sub>-lac290 | Transformation of CLK131 with pP<sub>*fixT*</sub>-lac290 |
| CLK1939 | NA1000 pMT335-*higX* pP<sub>*fixT*</sub>-lac290 | Transformation of CLK1664 with pP<sub>*fixT*</sub>-lac290 |
| CLK1940 | NA1000 pMT335-*fixK* pP<sub>*fixT*</sub>-lac290 | Transformation of CLK1971 with pP<sub>*fixT*</sub>-lac290 |
| CLK1926 | NA1000 pP<sub>*sp*</sub>-lac290 | Transformation of NA1000 with pP<sub>*sp*</sub>-lac290 |
| CLK1927 | Δ*higX* pP<sub>*sp*</sub>-lac290 | Transformation of CLK1659 with pP<sub>*sp*</sub>-lac290 |
| CLK1928 | NA1000 pMT335 pP<sub>*sp*</sub>-lac290 | Transformation of CLK131 with pP<sub>*sp*</sub>-lac290 |
| CLK1929 | NA1000 pMT335-*higX* pP<sub>*sp*</sub>-lac290 | Transformation of CLK1664 with pP<sub>*sp*</sub>-lac290 |
| CLK1930 | NA1000 pMT335-*fixK* pP<sub>*sp*</sub>-lac290 | Transformation of CLK1971 with pP<sub>*sp*</sub>-lac290 |
| CLK1931 | NA1000 pP<sub>*sn*</sub>-lac290 | Transformation of NA1000 with pP<sub>*sn*</sub>-lac290 |
| CLK1932 | Δ*higX* pP<sub>*sn*</sub>-lac290 | Transformation of CLK1659 with pP<sub>*sn*</sub>-lac290 |
| CLK1933 | NA1000 pMT335 pP<sub>*sn*</sub>-lac290 | Transformation of CLK131 with pP<sub>*sn*</sub>-lac290 |
| CLK1934 | NA1000 pMT335-*higX* pP<sub>*sn*</sub>-lac290 | Transformation of CLK1664 with pP<sub>*sn*</sub>-lac290 |
| CLK1935 | NA1000 pMT335-*fixK* pP<sub>*sn*</sub>-lac290 | Transformation of CLK1971 with pP<sub>*sn*</sub>-lac290 |

*Supplementary Dataset S1. All differentially abundant proteins that were observed in the higX overexpression vs. empty vector comparison*.

*Supplementary Dataset S2. All differentially abundant proteins that were observed in the higX deletion vs. WT comparison*.

## Data availability

All ChIP-Seq data are available in the text and supplementary material of our previous study ^21^ and the primary sequencing data are deposited in GEO under accession number GSE310922. The proteomics primary data has been deposited in the PRIDE repository (accession number pending).

## Author contributions

CLK conceptualised and designed the study. SN, IT, NVH, AN and MRL performed experiments. NVH, AN, MRL and CLK analysed data. NVH, MRL and CLK wrote the paper.

## Acknowledgements

This study was funded by a grant from Independent Research Fund Denmark to CLK and a grant from the Independent Research Fund Denmark to MRL. The MS experiments were performed using instrumentation in the PLATO infrastructure. PLATO is supported by a generous grant from the Danish Agency of Higher Education and Science to establish the PLATO research infrastructure: Danish National Mass Spectrometry Platform for Proteomics and Biomolecular Imaging (grant no. 5229-00012B, www.sdu.dk/PLATO). We thank Lykke Haastrup Hansen and Olliver Aagaard for technical assistance.

